# The cell competition factor Xrp1 promotes both developmental cell elimination and tissue growth in *Drosophila*

**DOI:** 10.64898/2026.12.06.771682

**Authors:** Takato Nakano, Bungo Kakemura, Tatsushi Igaki

## Abstract

During development, tissues must coordinate cell elimination with cell proliferation to achieve proper organ size and architecture. Yet how cellular stress responses contribute to the coordination of these seemingly opposing processes remains poorly understood. Here, we show that Xrp1, a stress-responsive transcription factor known to promote loser cell elimination during cell competition, plays dual roles in developmental cell elimination and tissue growth in the *Drosophila* wing. Xrp1-positive cells sporadically emerge in the developing wing epithelium, in part through PERK-ATF4 signaling. These cells exhibit hallmarks of loser cells, including *hid* expression and autophagosome accumulation, and a subset undergoes Xrp1-dependent apoptotic elimination, suggesting the occurrence of endogenous cell competition during normal development. Higher Xrp1 levels are associated with increased *hid* expression. Strikingly, despite suppressing developmental apoptosis, depletion of Xrp1 results in smaller adult wings with fewer cells. Xrp1 depletion reduces basal caspase activity in the developing wing disc, and depletion of the effector caspase Dcp-1 similarly impairs wing growth. Furthermore, in *RpS3* heterozygous *Minute* mutants, in which Xrp1 is moderately upregulated throughout the wing epithelium, depletion of either Xrp1 or Dcp-1 suppresses wing enlargement. Together, these findings uncover an unexpected growth-promoting function of Xrp1 and suggest that quantitative control of Xrp1 may coordinate developmental cell elimination with tissue growth by modulating caspase activity.

## Introduction

During organ development, tissues must coordinate cell proliferation, differentiation, and elimination to achieve appropriate size and architecture (Conlon and Raff, 1999; Boulan and Léopold, 2021). Apoptosis plays a fundamental role in this process by removing unnecessary or compromised cells (Jacobson, Weil and Raff, 1997; Fuchs and Steller, 2011). Central to the execution of apoptosis are caspases, a family of cysteine proteases that cleave a wide range of cellular substrates (Fuchs and Steller, 2011). However, accumulating evidence indicates that caspase activation does not necessarily lead to cell death (Shalini *et al*., 2015; Nakajima and Kuranaga, 2017). Caspases also participate in diverse physiological processes, including cell differentiation (Fernando *et al*., 2002; Fujita *et al*., 2008), cellular remodeling (Arama, Agapite and Steller, 2003; Williams *et al*., 2006), and tissue growth (Yosefzon *et al*., 2018; Shinoda *et al*., 2019, 2026), independently of apoptosis. The biological consequences of caspase activation may therefore depend not simply on whether caspases are activated, but also on the magnitude, duration, and spatial restriction of their activity (Florentin and Arama, 2012; Roux *et al*., 2015; Nakajima and Kuranaga, 2017). This functional duality raises a fundamental question of how developing tissues regulate caspase activity to coordinate cell elimination with tissue growth.

The developing *Drosophila* wing provides an excellent model for investigating these distinct functions of caspases. The wing imaginal disc expands from a primordium of only a few dozen cells into a large epithelium during larval development (Mandaravally Madhavan and Schneiderman, 1977; Tripathi and Irvine, 2022). During this process, developmental apoptosis contributes to the regulation of final wing size and shape (Milán, Campuzano and García-Bellido, 1997; Matamoro-Vidal *et al*., 2024). In contrast, basal activity of the effector caspases Dcp-1 and Decay promotes wing growth independently of apoptosis and the initiator caspase Dronc (Shinoda *et al*., 2019). Recent studies have identified the autophagy-Bruce axis as a regulatory mechanism of non-lethal Dcp-1 activity and wing growth (Shinoda *et al*., 2026) and revealed distinct roles for the pro-apoptotic genes *hid* and *reaper* in apoptotic and non-apoptotic caspase activation, respectively (Hou *et al*., 2026). Despite these advances, how cellular stress responses contribute to the regulation of apoptotic and non-apoptotic caspase activities during normal development remains poorly understood.

One biological process in which cellular stress is linked to apoptotic cell elimination is cell competition, a mechanism of cellular quality control in which cells with lower fitness (losers) are eliminated through interactions with fitter neighboring cells (winners) (Morata and Ripoll, 1975). In *Drosophila*, the stress-responsive transcription factor Xrp1 plays a central role in the elimination of loser cells during cell competition (Baillon *et al*., 2018; Lee *et al*., 2018). We recently revealed that Xrp1 is required for the elimination of a broad range of genetically induced loser cells (Matsumoto *et al*., 2026). Xrp1 expression is regulated through distinct stress-responsive mechanisms, including RpS12-dependent alternative splicing and post-transcriptional regulation mediated by the integrated stress response (ISR) (Langton *et al*., 2021; Ochi *et al*., 2021; Kiparaki *et al*., 2022; Cazals *et al*., 2026; Kakemura *et al*., 2026; Tsakiri *et al*., 2026). Beyond its role in cell competition, Xrp1 contributes to the DNA damage response and protects photoreceptors exposed to chronic light stress (Katow *et al*., 2026; Khan, Rusan and Baker, 2026). These findings raise the possibility that Xrp1 plays broader physiological roles in tissue development. However, whether Xrp1 contributes to cell elimination during normal development and how it influences tissue growth remain unclear.

Here, we show that Xrp1 plays dual roles in developmental cell elimination and tissue growth in the *Drosophila* wing. We find that Xrp1 is sporadically induced in the developing wing epithelium, in part through PERK–ATF4 signaling, and that a subset of Xrp1-positive cells undergoes apoptosis. Higher Xrp1 levels are associated with a greater likelihood of hid expression, suggesting that the propensity for cell elimination may depend on the level of Xrp1 rather than its presence alone. Unexpectedly, despite suppressing developmental apoptosis, loss of Xrp1 results in smaller adult wings with fewer cells. We further show that Xrp1 depletion reduces basal caspase activity and that depletion of the effector caspase Dcp-1 similarly impairs wing growth. The growth-promoting role of Xrp1 is also evident in *Minute* mutants, in which Xrp1 is broadly upregulated and contributes to wing enlargement. Together, our findings uncover an unexpected physiological function of Xrp1 in promoting tissue growth and suggest that quantitative control of a stress-responsive transcription factor may enable developing tissues to coordinate cell elimination with tissue growth by modulating caspase activity.

## Results

### Xrp1 promotes sporadic cell elimination during normal development

Xrp1 is a stress-responsive transcription factor required for apoptotic elimination of genetically induced loser cells. To explore the physiological role of Xrp1 during normal development, we first sought to characterize the temporal dynamics of endogenous Xrp1 expression in the developing wing epithelium. We performed Xrp1 immunostaining of *Drosophila* wing imaginal discs from *w^1118^* control larvae at multiple time points after egg laying (AEL). Xrp1-positive cells were detected sporadically in the *w^1118^* control wing discs (Fig. 1A-C, S1A-H), consistent with a previous observation in non-irradiated wing discs (Khan, Rusan and Baker, 2026). The density of Xrp1-positive cells was highest early in the observation period and declined toward 116 h AEL (Fig. 1D, S1J,K). Xrp1-positive cells were also more abundant in the anterior compartment where apoptosis occurs more frequently (Matamoro-Vidal *et al*., 2024) (Fig. S1I). Notably, we found that a subset of Xrp1-positive cells was also positive for cleaved Dcp-1 (c-Dcp-1), a marker of caspase activation (Fig. 1A’’–C’’ and Fig. S1A’’-H’’). Quantification revealed that approximately 30% of c-Dcp-1-positive cells were positive for Xrp1 (Fig. 1E). Consistent with this observation, activation of the GC3Ai reporter, a sensitive indicator of caspase activation (Schott *et al*., 2017), was also detected in a subset of Xrp1-positive cells (Fig. S1L).

**Fig. 1.**
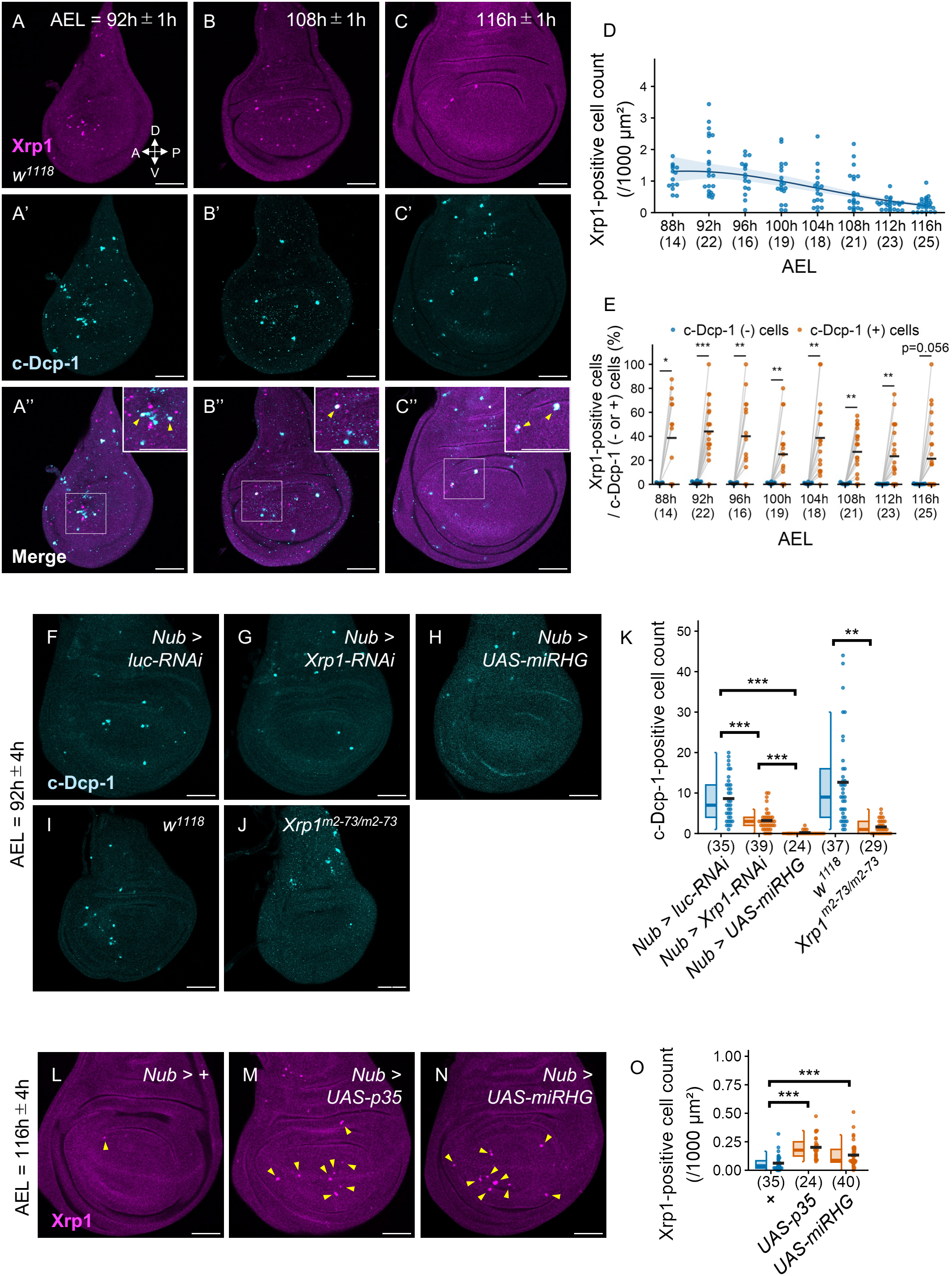
Xrp1 promotes sporadic cell elimination during normal development. (A-C) Wing discs from *w^1118^* larvae collected at the indicated hours after egg laying (AEL). Egg laying was allowed for 2 h. Wing discs were stained with anti-Xrp1 and anti-cleaved Dcp-1 antibodies. Scale bars, 50 μm. White rectangles indicate the areas shown at higher magnification in the upper-right insets. Yellow arrowheads indicate Xrp1 and c-Dcp-1 double-positive cells. (D) Dot plot showing Xrp1-positive cells per 1,000 µm² of wing pouch area at each AEL time point. Numbers in parentheses indicate the sample size. The blue curve shows the fitted values from a negative binomial regression model of Xrp1-positive cell counts, with tissue area included as an offset. The light blue shaded area indicates the 95% confidence interval of the fitted curve. Each dot represents a measurement from a single wing disc. (E) Quantification of Xrp1-positive cells in c-Dcp-1-negative and -positive cells at the indicated time points. Statistical significance was assessed using the Wilcoxon signed-rank test. Numbers in parentheses indicate the sample size. Across all eight time points (88–116 h AEL), 325 of the 1,078 c-Dcp-1-positive cells (30.1%) detected in 158 wing discs were Xrp1-positive. (F-J) Wing discs from larvae of *Nub > luc-RNAi* (F), *Nub >Xrp1-RNAi* (G), *Nub > miRHG* (H), *w^1118^* (I) or *Xrp1^m2-73/m2-73^* (J) collected at 92 h AEL and stained with anti-cleaved Dcp-1 antibody. Scale bars, 50 μm. (K) Quantification of cleaved Dcp-1-positive cells in the genotypes shown in (F-J). Numbers in parentheses indicate the sample size. Data are shown as box plots overlaid with individual data points. Each dot represents a measurement of an individual wing disc. Statistical significance was assessed using the Kruskal–Wallis test followed by the Steel–Dwass test. (L-N) Wing discs from larvae collected at 116 h AEL expressing *GFP* (L)*, GFP+p35* (M) *or GFP+miRHG* (N) under *Nub-Gal4* control stained with anti-Xrp1 antibody. Yellow arrowheads indicate Xrp1-positive cells. Scale bars, 50 μm. (O) Quantification of Xrp1-positive cells per 1,000 µm² of wing pouch area in the genotypes shown in (L–N). Numbers in parentheses indicate the sample size. Data are shown as box plots overlaid with individual data points. Each dot represents a measurement from a single wing disc. Statistical significance was assessed using the Kruskal–Wallis test followed by the Steel–Dwass test.

We next asked whether developmental apoptosis in the wing imaginal disc depends on Xrp1. Our c-Dcp-1 staining revealed that 0.22% of cells in the wing pouch were c-Dcp-1-positive. Importantly, the number of c-Dcp-1-positive cells was significantly reduced to less than half of the control level by loss of Xrp1 and was almost completely suppressed by overexpression of miRHG, a miRNA targeting the major pro-apoptotic genes *reaper (rpr)*, *hid*, and *grim* (Siegrist *et al*., 2010) (Fig. 1F-J, quantified in K). These results suggest that a substantial proportion of developmental apoptosis depends on Xrp1.

Next, we asked whether Xrp1-positive cells are eliminated from the tissue through apoptosis. Blocking apoptosis by p35 or miRHG overexpression resulted in an accumulation of Xrp1-positive cells in the wing pouch region at 116 h AEL (Fig. 1L-N, quantified in O). These results indicate that Xrp1 contributes to developmental apoptosis and that a subset of Xrp1-positive cells is eliminated from the epithelium through apoptosis during normal wing development.

### *Xrp1* levels are associated with *hid* expression

We next examined how endogenous Xrp1 expression is linked to caspase activation. Xrp1 has been implicated in *hid* induction in experimentally induced loser cells and after irradiation (Baillon *et al*., 2018; Khan, Rusan and Baker, 2026). We therefore examined whether *hid* expression is induced in Xrp1-positive cells during normal development using the *hid-EGFP-5’F-WT (hid-GFP)* reporter (Tanaka-Matakatsu *et al*., 2009). Approximately 47% of Xrp1-positive cells were positive for hid-GFP. Importantly, the probability of hid-GFP positivity increased with Xrp1 signal intensity (Fig. 2A, quantified in B). We then reanalyzed our Xrp1 and c-Dcp-1 co-staining data and found that only approximately 10% of Xrp1-positive cells were also positive for c-Dcp-1 (Fig. 2C).

**Fig. 2.**
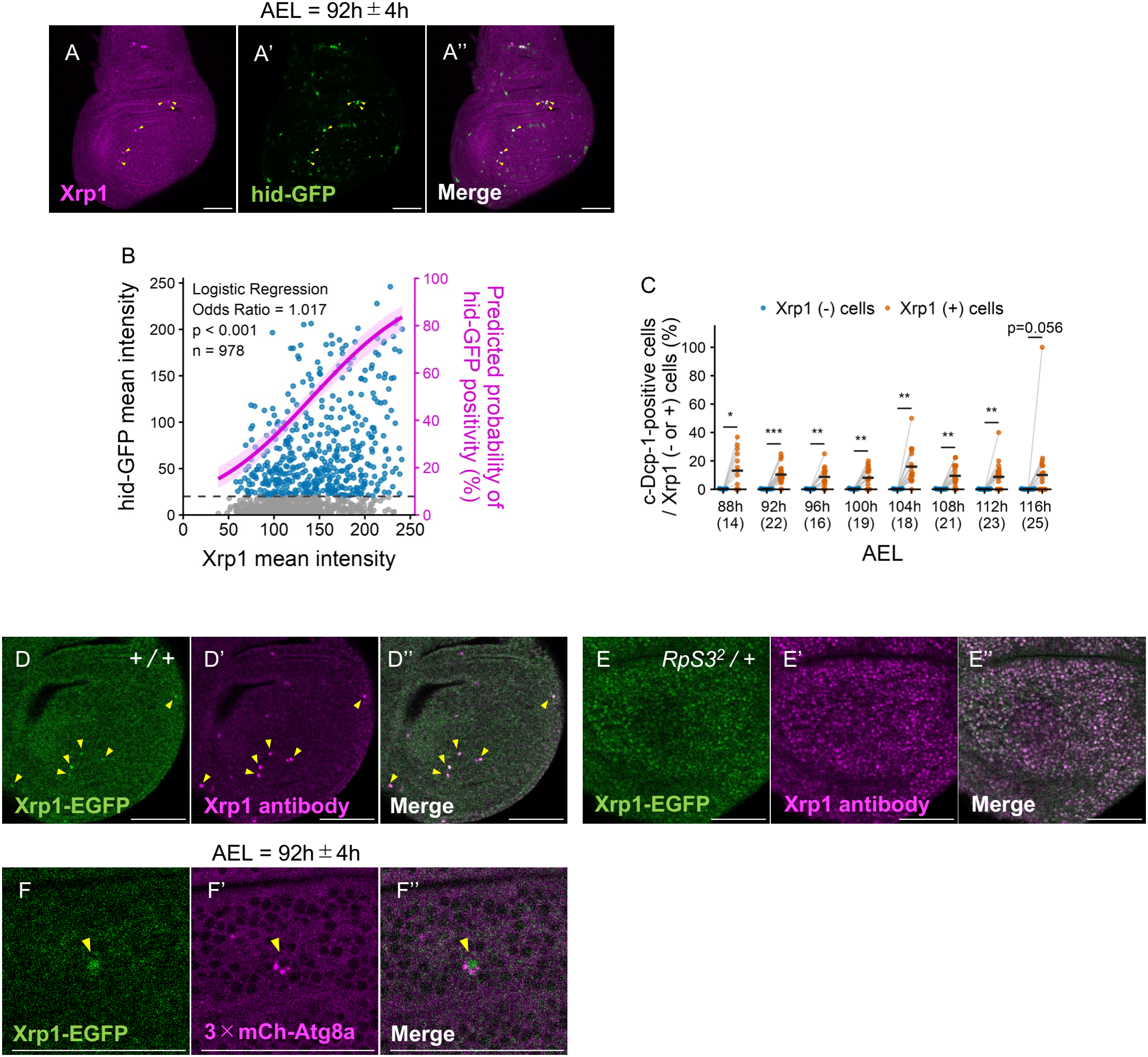
Xrp1 levels are associated with *hid* expression. (A) Wing discs from larvae collected at 92 h AEL expressing hid-GFP. Immunohistochemical staining was performed using anti-Xrp1 antibody. hid-GFP fluorescence was directly visualized without antibody amplification. 46.7% (457/978) of Xrp1-positive cells were hid-GFP positive. Yellow arrowheads indicate Xrp1/hid-GFP double-positive cells. Scale bars, 50 μm. (B) Dot plot showing the mean Xrp1 and hid-GFP fluorescence intensities in Xrp1-positive cells. Fluorescence intensities were measured in 978 Xrp1-positive cells across 21 wing discs. Each dot represents an individual Xrp1-positive cell. The magenta curve shows the fitted probability of hid-GFP positivity estimated using a logistic regression model, with Xrp1 mean intensity as the predictor. The light magenta shaded area indicates the 95% confidence interval of the fitted curve. The dashed line indicates the threshold used to define hid-GFP positivity. (C) Quantification of c-Dcp-1-positive cells in Xrp1-negative and -positive cells at the indicated time points. Statistical significance was assessed using the Wilcoxon signed-rank test. Numbers in parentheses indicate the sample size. Across all eight time points (88–116 h AEL), 325 of the 3,274 Xrp1-positive cells (9.9%) detected in 158 wing discs were c-Dcp-1-positive. (D) Wing discs from larvae collected at 92 h AEL expressing Xrp1-EGFP. Immunohistochemical staining was performed using anti-Xrp1 antibody. 56.5% (35/62) of cells positive for anti-Xrp1 staining were Xrp1-EGFP-positive. All Xrp1-EGFP-positive cells were anti-Xrp1 antibody staining positive. Yellow arrowhead, Xrp1-EGFP and Xrp1 antibody double positive cell. Scale bars, 50 μm. (E) Wing discs from larvae collected at 116 h AEL expressing Xrp1-EGFP in *RpS3^2^/+* background. Immunohistochemical staining was performed using anti-Xrp1 antibody. Scale bars, 50 μm. (F) Wing discs from larvae collected at 92 h AEL expressing 3×mCherry-Atg8a and Xrp1-EGFP. Xrp1-positive cells were visualized using Xrp1-EGFP. 37.6% (44/117) of Xrp1-EGFP-positive cells contained 3×mCherry-Atg8a-positive puncta. Yellow arrowheads indicate Xrp1-EGFP/3×mCherry-Atg8a double-positive cells. Scale bar, 50 μm.

We previously reported that the autophagy-Hid pathway contributes to the elimination of loser cells during cell competition (Nagata *et al*., 2019; Nagata and Igaki, 2024). We therefore examined whether autophagosomes accumulate in Xrp1-positive cells. To simultaneously visualize Xrp1 expression and autophagosomes, we generated an endogenous Xrp1-EGFP reporter (Fig. S2A). We confirmed that Xrp1-EGFP fluorescence was increased in *Minute* wing discs (Fig. 2D, E). We also checked Xrp1-EGFP fluorescence merged with immunostaining of Xrp1 protein, indicating that Xrp1-EGFP works and successfully detected the endogenous Xrp1-positive cells (Fig. 2D). Using this reporter with an autophagosome marker, 3×mCherry-Atg8a, we examined autophagosome accumulation in Xrp1-positive cells in the wing pouch at 92 h AEL, when these cells were relatively abundant (Fig. 1D). We found that autophagic puncta were detected in approximately 38% of Xrp1-EGFP-positive cells (Fig. 2F). These results suggest that endogenous Xrp1-positive cells exhibit features characteristic of loser cells of cell competition and that higher Xrp1 levels are associated with an increased propensity for pro-apoptotic signaling during normal development.

### PERK-ATF4 signaling contributes to endogenous Xrp1 induction

Having found that endogenous Xrp1-positive cells emerge during normal development, we next investigated the mechanisms underlying Xrp1 induction. We previously showed that Xrp1 is induced in *Minute* cells through RpS12-mediated alternative splicing (Kakemura *et al*., 2026). In addition, Xrp1 transcription is induced by p53 in response to DNA damage (Khan, Rusan and Baker, 2026). We therefore examined whether either of these pathways contributes to endogenous Xrp1 induction. However, neither the *RpS12^G97D^* mutation nor the expression of dominant-negative p53 (p53^H159N^) reduced the number of endogenous Xrp1-positive cells, suggesting that these pathways are not required for the induction of endogenous Xrp1 (Fig. 3A-F).

**Fig. 3.**
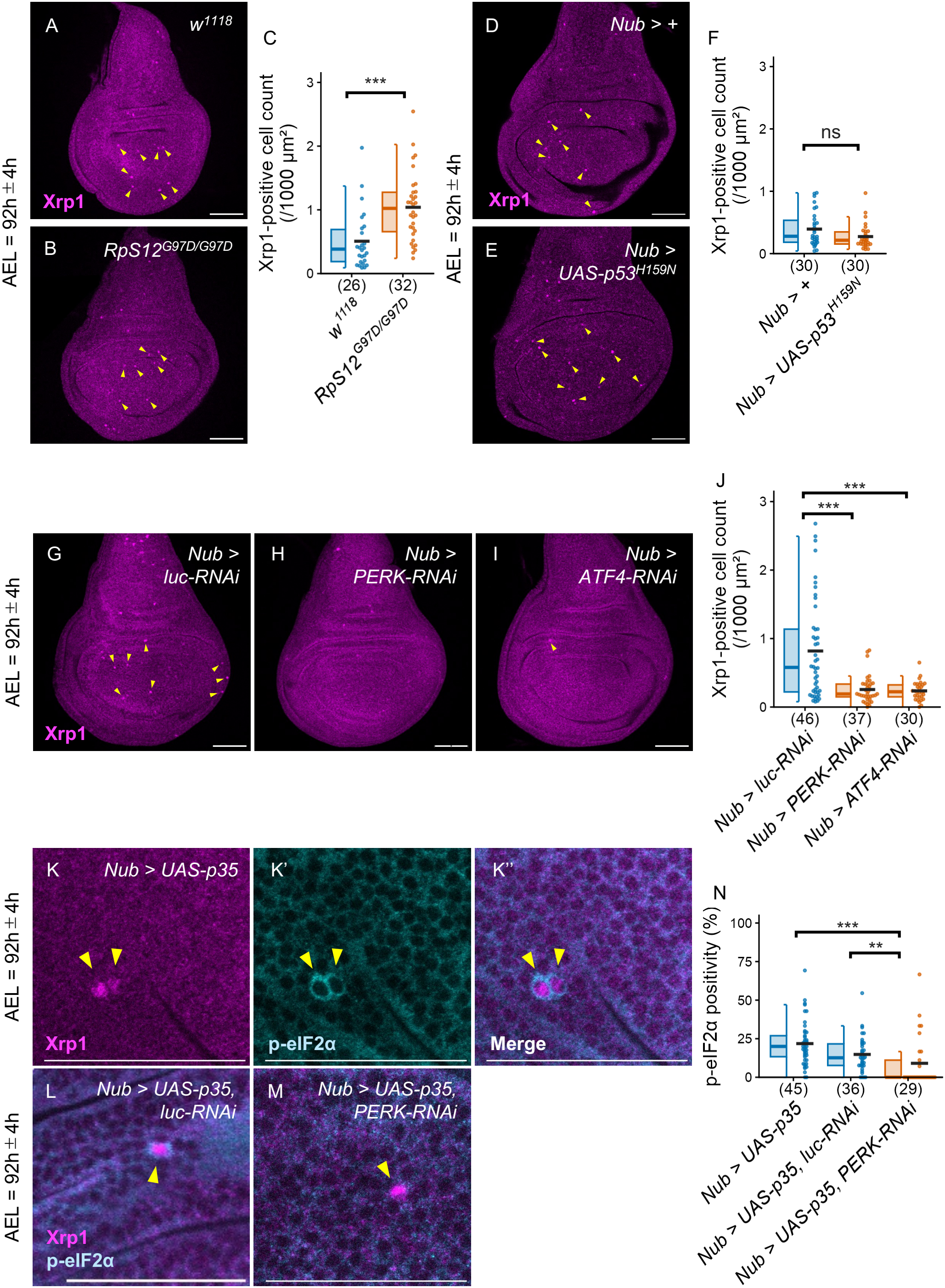
PERK-ATF4 signaling contributes to endogenous Xrp1 induction. (A,B) Wing discs from *w^1118^* or *RpS12^G97D/G97D^* larvae at 92 h AEL were immunostained with anti-Xrp1 antibody. Scale bars, 50 μm. (C) Quantification of Xrp1-positive cells per 1,000 µm² of wing pouch area in the genotypes shown in (A, B). Numbers in parentheses indicate the sample size. Data are shown as box plots overlaid with individual data points. Each dot represents a measurement from a single wing disc. Statistical significance was assessed using the Wilcoxon rank-sum test. (D,E) Wing discs from larvae expressing *GFP or GFP+p53^H159N^* under *Nub-Gal4* control at 92 h AEL were immunostained with anti-Xrp1 antibody. Scale bars, 50 μm. (F) Quantification of Xrp1-positive cells per 1,000 µm² of wing pouch area in the genotypes shown in (D,E). Numbers in parentheses indicate the sample size. Data are shown as box plots overlaid with individual data points. Each dot represents a measurement from a single wing disc. Statistical significance was assessed using the Wilcoxon rank-sum test. (G-I) Wing discs from larvae expressing *luc-RNAi, PERK-RNAi* or *ATF4-RNAi* under *Nub-Gal4* control collected at 92 h AEL were immunostained with anti-Xrp1 antibody. Scale bars, 50 μm. (J) Quantification of Xrp1-positive cells per 1,000 µm² of wing pouch area in the genotypes shown in (G-I). Numbers in parentheses indicate the sample size. Data are shown as box plots overlaid with individual data points. Each dot represents a measurement from a single wing disc. Statistical significance was assessed using Kruskal-Wallis test followed by the Steel-Dwass test. (K-K’’) Wing discs from larvae at 92 h AEL expressing *p35* under *Nub-Gal4* control were immunostained with anti-Xrp1 and anti-phospho-eIF2α antibodies. Scale bars, 50 μm. (L,M) Wing discs from larvae at 92 h AEL expressing *p35* with *luc-RNAi or PERK-RNAi* under *Nub-Gal4* control were immunostained with anti-Xrp1 and anti-phospho-eIF2α antibodies. Scale bars, 50 μm. (N) Quantification of p-eIF2α-positive cells among Xrp1-positive cells in the genotypes shown in (K-M). Numbers in parentheses indicate the sample size. Data are shown as box plots overlaid with individual data points. Each dot represents a measurement from a single wing disc. Statistical significance was assessed using Kruskal-Wallis test followed by the Steel-Dwass test.

We next focused on the integrated stress response (ISR), another pathway known to induce Xrp1. ISR signaling regulates Xrp1 expression at both transcriptional and translational levels. Phosphorylation of eIF2α alleviates upstream open reading frame (uORF)-mediated translational repression of Xrp1, while ATF4, a downstream effector of the ISR, promotes Xrp1 transcription (Langton *et al*., 2021; Ochi *et al*., 2021; Kiparaki *et al*., 2022; Cazals *et al*., 2026; Kakemura *et al*., 2026; Katow *et al*., 2026). We therefore examined whether the ISR contributes to endogenous Xrp1 induction. Knockdown of either *PERK* or *ATF4* significantly reduced the number of endogenous Xrp1-positive cells, indicating that the PERK-eIF2α-ATF4 pathway contributes to endogenous Xrp1 induction (Fig. 3G-I, quantified in J).

To assess eIF2α phosphorylation in endogenous Xrp1-positive cells, we examined phosphorylated eIF2α (p-eIF2α) staining in wing discs expressing the caspase inhibitor p35. Consistent with the involvement of PERK signaling, approximately 20% of Xrp1-positive cells showed detectable eIF2α phosphorylation, and this portion was markedly reduced by PERK knockdown (Fig. 3K-M, quantified in N). Together, these findings suggest that endogenous Xrp1 induction is mediated, at least in part, by PERK-dependent ISR signaling in a subset of cells within the developing epithelium.

### Xrp1 promotes wing growth and sustains basal caspase activity

Having established that Xrp1 contributes to cell elimination during normal development, we next investigated its physiological role in tissue growth. Given that a substantial proportion of developmental cell death in the wing epithelium depends on Xrp1 (Fig. 1F-K), we initially hypothesized that loss of *Xrp1* would lead to tissue enlargement. To test this possibility, we examined adult wings following *Xrp1* knockdown using *Nub-Gal4*. Unexpectedly, rather than causing wing enlargement, *Xrp1* knockdown significantly reduced adult wing size (Fig. 4A,B). To understand the basis of this unexpected phenotype, we next asked whether this reduction reflected changes in cell number or size. Strikingly, despite suppressing developmental cell death (Fig. 1F-K), *Xrp1* knockdown resulted in significantly fewer cells in adult wings, with only a modest reduction in cell size (Fig. S3B). Thus, the reduction in wing size was primarily attributable to a decrease in cell number. Consistent with this observation, homozygous *Xrp1* mutants exhibited a reduction in the size of the posterior wing compartment and in the cell number of the entire wing (Fig. S3D-F). These results revealed an unexpected requirement for Xrp1 in maintaining wing cell number and promoting tissue growth.

**Fig. 4.**
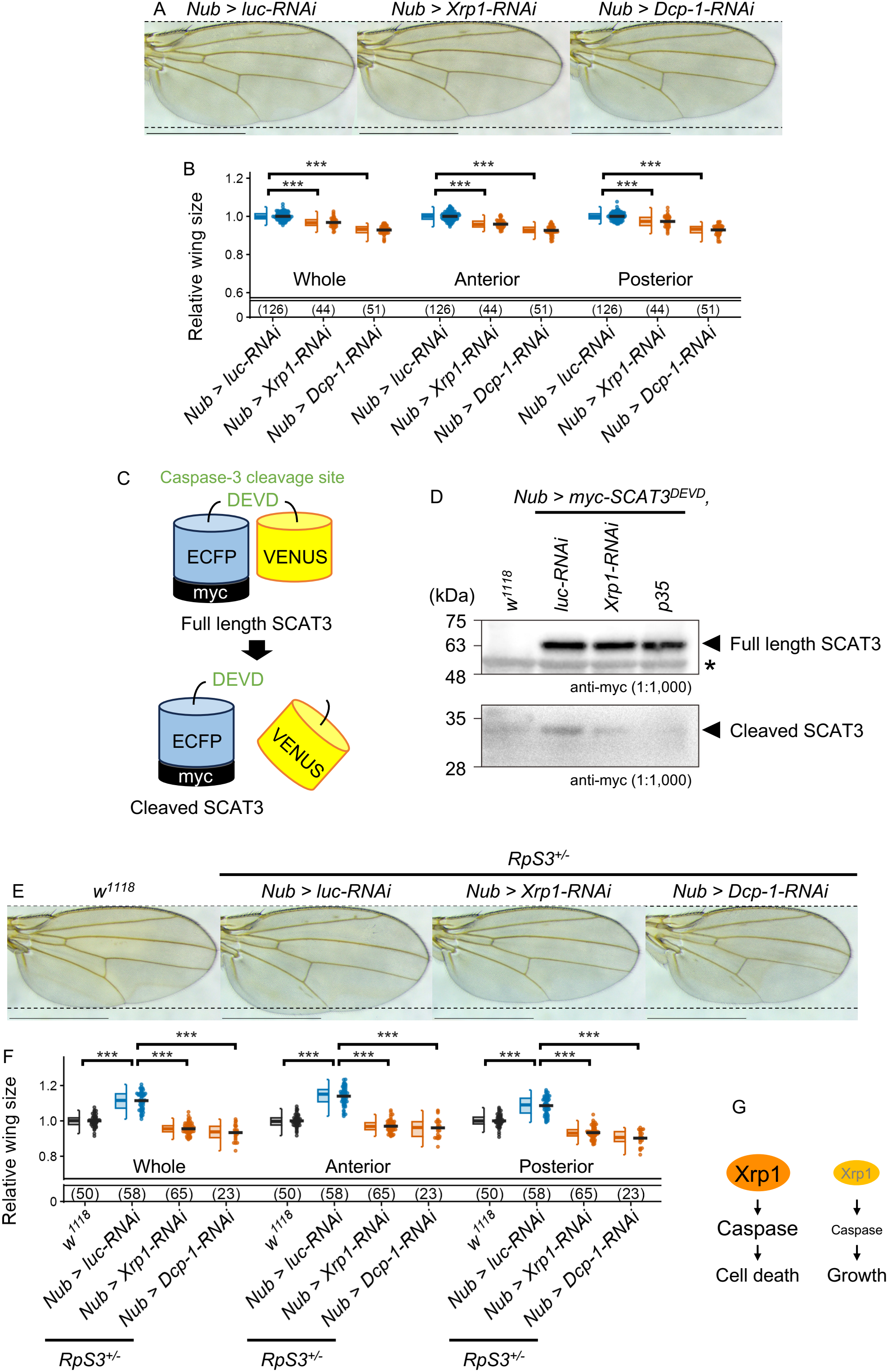
Xrp1 promotes wing growth and sustains basal caspase activity. (A) Representative images of adult female *Drosophila* wings of *Nub > luc-RNAi, Nub >Xrp1-RNAi or Nub >Dcp-1-RNAi*. Scale bar, 1 mm. (B) Quantification of relative size of adult wing of the genotypes shown in (A). Numbers in parentheses indicate the sample size. The whole wing area and the areas of the anterior and posterior compartments were quantified for each wing. Data were normalized to the *Nub > luc-RNAi*, which was set to 1. Statistical significance was assessed using Kruskal-Wallis test followed by the Steel-Dwass test. (C) Schematic of SCAT3 probe. (D) Western blotting of full-length and cleaved SCAT3 (anti-Myc tag antibody) with wing discs of indicated genotypes. Black arrowheads, full-length and cleaved SCAT3. Asterisk, non-specific band. Full-length and cleaved SCAT3 were detected on the same membrane. Contrast was increased in the cleaved SCAT3 panel to improve band visibility. (E) Representative images of adult female *Drosophila* wings of *w^1118^* or those of *Nub > luc-RNAi, Nub >Xrp1-RNAi or Nub >Dcp-1-RNAi* in *RpS3^+/−^* background. Scale bar, 1 mm. (F) Quantification of relative size of adult wing of the genotypes shown in (E). Numbers in parentheses indicate the sample size. The whole wing area and the areas of the anterior and posterior compartments were quantified for each wing. Data were normalized to *w^1118^*, which was set to 1. Statistical significance was assessed using Kruskal-Wallis test followed by the Steel-Dwass test. (G) Relationship between cell fate and Xrp1-Caspase activity during the normal tissue development.

Given that Xrp1 promotes apoptotic cell death, this unexpected growth-promoting function prompted us to examine the contribution of caspase activity to wing growth. Previous studies have shown that basal caspase activity promotes wing growth independently of apoptosis (Shinoda *et al*., 2019). Consistent with this finding, knockdown of the effector caspase *Dcp-1* significantly reduced both wing size and cell number (Fig. 4A, B, S3B). These phenotypic similarities raise the possibility that the growth-promoting function of Xrp1 involves the non-apoptotic activity of effector caspases. To examine whether Xrp1 regulates basal caspase activity, we used the caspase activity reporter SCAT3 and assessed its cleavage following Xrp1 depletion (Takemoto *et al*., 2003; Shinoda *et al*., 2019) (Fig. 4C). Indeed, knockdown of *Xrp1* reduced the level of cleaved SCAT3 relative to the control, as did expression of the caspase inhibitor p35 (Fig. 4D). These results suggest that Xrp1 may promote wing growth by sustaining basal caspase activity.

To further investigate the growth-promoting function of Xrp1, we took advantage of *Minute* mutants, in which Xrp1 is broadly upregulated. Although *Minute* heterozygous cells undergo Xrp1-dependent cell elimination when surrounded by wild-type cells, *Minute* heterozygous animals can develop into viable adults despite widespread Xrp1 upregulation. Previous studies have shown that some *Minute* mutants develop enlarged adult wings (Marygold, Coelho and Leevers, 2005; Lin *et al*., 2011). Consistent with this observation, we found that both *RpS3* and *RpS18* heterozygous *Minute* mutants exhibited enlarged adult wings, primarily due to an increase in cell number, and, remarkably, that this enlargement was abolished by loss of Xrp1 (Fig. 4E, F, S3C-F). Given that depletion of either Xrp1 or Dcp-1 impaired wing growth under physiological conditions, we next asked whether Dcp-1 also contributes to wing enlargement in *Minute* mutants. Indeed, Dcp-1 knockdown suppressed the increase in wing size and cell number in *RpS3* mutants, similar to Xrp1 knockdown (Fig. 4E, F, S3C). Together, these findings reveal that Xrp1, despite its established role in cell elimination, promotes epithelial growth under both normal and ribosomal stress conditions, potentially through the regulation of basal caspase activity.

## Discussion

Here, we show that Xrp1, a central regulator of loser cell elimination during cell competition, promotes both developmental cell elimination and epithelial growth in the *Drosophila* wing. Xrp1 levels were associated with the expression of the pro-apoptotic gene *hid*, suggesting a quantitative relationship between Xrp1 expression and pro-apoptotic signaling. Strikingly, despite suppressing developmental apoptosis, loss of Xrp1 resulted in smaller adult wings with fewer cells. Our findings suggest that this unexpected growth-promoting function of Xrp1 involves the regulation of basal caspase activity. These results expand the physiological role of Xrp1 beyond cell elimination, revealing an unexpected connection between cellular quality control and epithelial growth.

An important question raised by our findings is whether Xrp1-dependent developmental cell elimination represents endogenous cell competition. Previous studies have demonstrated that cell competition contributes to normal development by eliminating cells with inappropriate morphogen signaling or impaired mitochondrial function (Akieda *et al*., 2019; Hashimoto and Sasaki, 2019; Lima *et al*., 2021). In *Drosophila* wing discs, sporadic Xrp1-positive cells have previously been observed (Khan, Rusan and Baker, 2026). However, their physiological regulation and contribution to tissue development have remained unclear. In this study, we found that these sporadic Xrp1-positive cells exhibit features of characteristic of loser cells, including hid induction and autophagosomal accumulation, and that a subset of these cells is eliminated from the epithelium through apoptosis. We also found that endogenous Xrp1 induction involves PERK–ATF4 signaling, suggesting that cellular stress responses contribute to the emergence of these cells. These observations raise the possibility that the molecular machinery of cell competition operates during normal development to eliminate spontaneously arising stressed cells. Whether the elimination of these cells depends on differences in fitness between neighboring cells remains to be determined.

An intriguing implication of our findings is that the extent of Xrp1 activation may influence cell fate. In most studies of cell competition, winner and loser cells are often studied as distinct populations. However, physiological stress responses may vary in magnitude among individual cells. Indeed, only a small fraction of endogenous Xrp1-positive cells exhibited detectable apoptotic caspase activation at any given time. We found that the probability of hid expression increased with Xrp1 signal intensity, suggesting that stronger Xrp1 activation favors pro-apoptotic signaling. Recent studies have highlighted that apoptotic commitment depends not only on caspase activity but also on its magnitude, temporal dynamics, and the physiological history of individual cells (Cumming *et al*., 2026). Our findings suggest that quantitative regulation of Xrp1 may provide an additional layer of control over cell elimination. Thus, rather than simply switching cells from a viable to an apoptotic state, Xrp1 may modulate their propensity for elimination in a quantitative manner. Whether Xrp1 levels directly determine cell fate or reflect differences in underlying cellular stress remains to be determined. This distinction may be particularly relevant in tissues where Xrp1 is induced broadly rather than sporadically, as observed in *Minute* mutants.

Our findings in *Minute* mutants further highlight the context-dependent nature of Xrp1 function. Classical studies showed that *Minute* cells are eliminated when surrounded by *wild-type* cells but can survive in tissues composed entirely of *Minute* cells (Morata and Ripoll, 1975). Xrp1 has been shown to mediate reduced protein synthesis and growth in *Minute* cells (Lee *et al*., 2018). Remarkably, we found that Xrp1 was required for wing enlargement in both *RpS3* and *RpS18* heterozygous mutants, revealing an unexpected growth-supporting role for Xrp1. Moreover, this Xrp1-dependent tissue enlargement was primarily attributable to an increase in cell number. Thus, although Xrp1 has been implicated in the suppression of cellular growth in *Minute* mutants, it can promote tissue growth at the organ level. Interestingly, Xrp1 was recently shown to promote ectopic sensory organ formation in strong *Minute* mutants (Pi *et al*., 2026), suggesting that its developmental functions extend beyond cell elimination and growth suppression. Together, these findings highlight how the consequences of Xrp1 activation can differ depending on the cellular and tissue context.

How does Xrp1 support epithelial growth despite its established role in promoting cell elimination? Our findings point to a role for basal caspase activity. Beyond their apoptotic functions, caspases also regulate developmental processes independently of cell death, termed caspase-dependent non-lethal cellular processes (CDPs) (Aram, Yacobi-Sharon and Arama, 2017; Shinoda and Miura, 2024). In *Drosophila*, the effector caspases Dcp-1 and Decay promote imaginal tissue growth independently of apoptosis and Dronc (Shinoda *et al*., 2019). More recently, the autophagy-Bruce pathway was shown to regulate non-lethal Dcp-1 activity and wing growth (Shinoda *et al*., 2026). Extending these findings, we found that Xrp1 depletion reduced basal caspase activity in developing wing discs. Furthermore, Dcp-1 knockdown reduced wing size and cell number under normal developmental conditions and suppressed wing enlargement in *Minute* mutants, phenocopying the effect of Xrp1 depletion. Together, these results support a functional relationship between Xrp1 and caspase-dependent growth regulation, raising the possibility that Xrp1 sustains epithelial growth by maintaining basal, non-lethal caspase activity. Our findings thus identify cellular stress responses as a potential upstream regulatory input for growth-associated caspase activity. Whether Xrp1 regulates apoptotic and non-apoptotic caspase activities through distinct downstream mechanisms remains an important question.

An alternative, potentially complementary mechanism is that Xrp1-dependent cell elimination influences tissue growth through compensatory responses. Previous studies have shown that apoptotic signaling can stimulate proliferation in neighboring cells through caspase-dependent pathways, including JNK and Wingless signaling (Huh, Guo and Hay, 2004; Ryoo, Gorenc and Steller, 2004). However, these mechanisms have been primarily characterized in experimentally perturbed tissues, and their contribution to compensatory proliferation varies with cellular context (Pérez-Garijo, Shlevkov and Morata, 2009). More recently, mild local induction of apoptosis was shown to trigger a tissue-wide compensatory response that helps maintain final wing size without increasing local proliferation (Staneva *et al*., 2026). Thus, Xrp1-dependent developmental apoptosis may also contribute to tissue growth through non-cell-autonomous mechanisms. The relative contributions of non-lethal caspase activity and apoptosis-induced compensatory responses to Xrp1-dependent growth regulation remain to be elucidated.

Our findings suggest a model in which the outcomes of Xrp1 activation depend on its expression level and cellular context. At lower or moderate levels, Xrp1 may support tissue growth by maintaining basal caspase activity, whereas stronger activation may favor pro-apoptotic signaling and cell elimination. Rather than acting simply as a switch for cell elimination, Xrp1 may enable developing tissues to sustain growth while selectively removing stressed cells by cell competition (Fig. 5). This dual function of Xrp1 raises the possibility that cellular stress responses serve not only as a mechanism of cellular quality control but also as an integral component of tissue growth regulation during normal development.

**Fig. 5.**
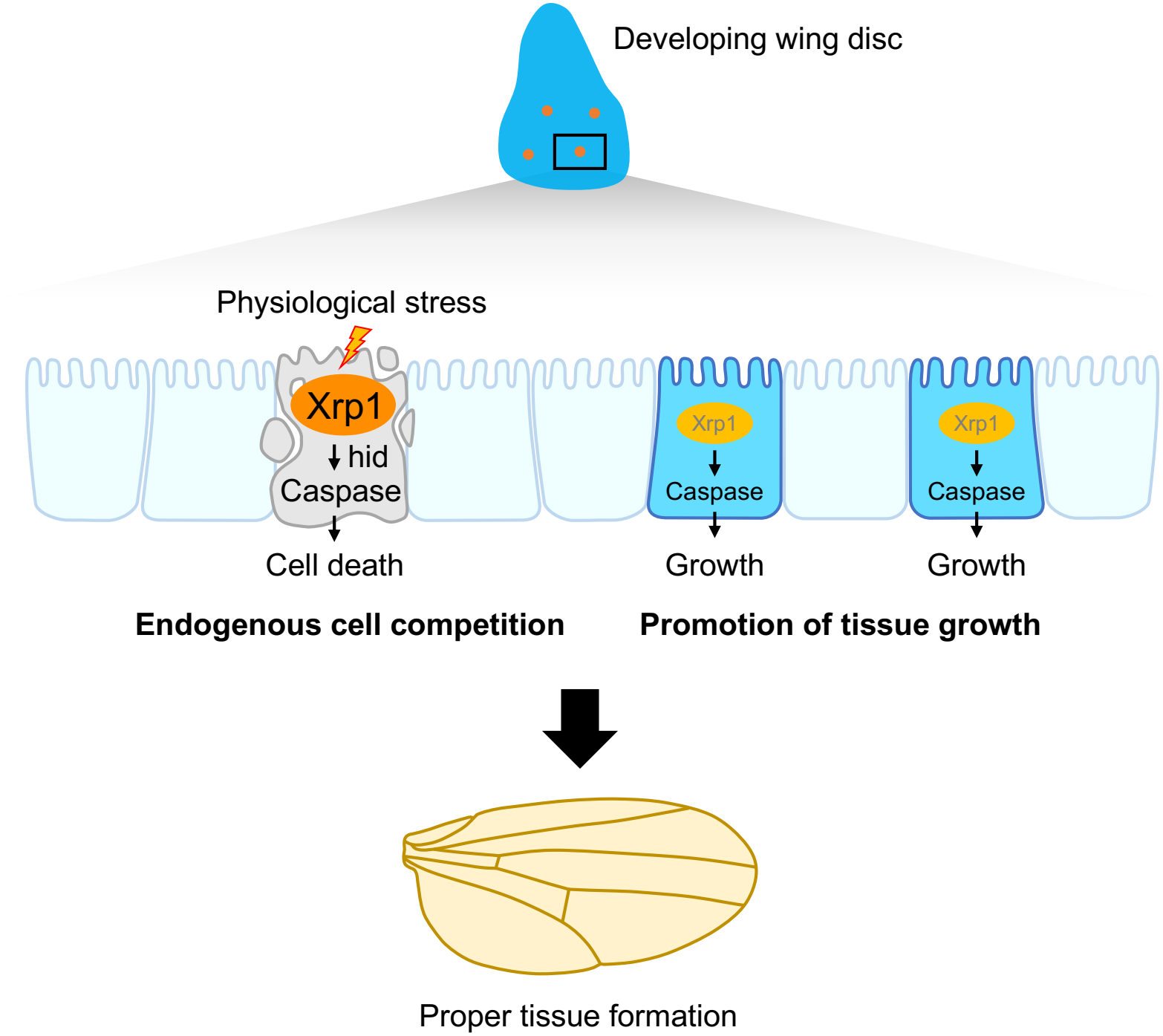
Proposed model for coordination of developmental apoptosis and tissue growth by Xrp1 in *Drosophila* wing development. During normal Drosophila epithelial tissue development, Xrp1 regulates caspase activity. Whereas stronger activation of Xrp1-caspase axis triggers endogenous cell death, mild activation promotes tissue growth through basal caspase activity. The elimination of compromised cells and growth promotion ensure proper wing formation.

## Materials and methods

### Fly strains

*Drosophila melanogaster* strains were raised at 25 °C in vials containing a standard cornmeal-yeast food. The strains used for analyses are as follows: *Xrp1^m2-73^* (BDSC, #81270), *RpS12^G97D^* (a gift from N. Baker), *UAS-p53^H159N^* (BDSC, #8420), *RpS3^2^* (BDSC, #1696), *RpS18^M(2)56f^* (a gift from N. Baker), *UAS-Xrp1-RNAi^TRiP.HMS00053^* (BDSC, #34521), *UAS-p35* (BDSC, #5072), *UAS-miRHG* (Siegrist *et al.,* 2010), *hid-EGFP-5’F-WT* (BDSC, #50750), 3×mCherry-Atg8a (a gift from G. Juhasz), *UAS-GC3Ai* (BDSC, #84343), *UAS-luc-RNAi^TRiP.JF01355^* (BDSC, #31603), *UAS-PERK-RNAi^TRiP.GL00030^* (BDSC, #35162), *UAS-dcr2* (BDSC, #24650), *UAS-ATF4-RNAi^TRiP.JF02007^* (BDSC, #25985), *UAS-Dcp-1-RNAi^KK106134^* (VDRC, #107560), *UAS-myc-SCAT3^DEVD^* (DGRC, #119867). Detailed genotypes used in this study are provided in Supplementary data.

### Generation of Xrp1-EGFP

The *Xrp1-EGFP* allele was generated using the CRISPR/Cas9 system followed by homology-dependent repair (HDR). The design of the CRISPR target site, donor construct, and subsequent fly genome editing procedures were performed by WellGenetics Inc. A dsDNA donor plasmid was designed to insert an EGFP-loxP-3×P3-RFP-loxP cassette immediately upstream of the *Xrp1* stop codon, with 5’ and 3’ homology arms corresponding to the genomic sequences immediately upstream and downstream of the *Xrp1* stop codon, respectively. The guide RNA sequence used was as follows: 5’-AGTACCTGATGGAGCGCCAG-3’ Candidate knock-in lines were screened based on 3×P3-RFP expression, and correct insertion was confirmed by genomic PCR and sequencing.

### Immunohistochemistry and confocal imaging

20–30 virgin females of healthy strains were crossed with approximately 10 healthy males, then transferred to new vials for subsequent egg-laying. Egg laying was allowed for 8 h to synchronize developmental timing, unless otherwise indicated in each figure legend. Both male and female larvae were collected. The larvae were dissected in PBS and fixed in 4% paraformaldehyde for 5 min on ice, followed by 20 min at room temperature. Samples were then washed three times in PBT (PBS + 0.1% Triton X-100). Tissues were then blocked in PBT containing 5% normal donkey serum (Jackson ImmunoResearch, #017-000-121) and incubated with primary antibodies overnight at 4 °C.

Primary antibodies used were as follows: Rat anti-Xrp1 (Kakemura *et al.,* 2026, 1:100), Rabbit anti-cleaved *Drosophila* Dcp-1 (Asp215) (Cell Signaling Technology, #9578, 1:100), Rabbit anti-phospho-eIF2α (Cell Signaling Technology, #3597, 1:100).

Secondary antibodies used were as follows: Goat anti-Rat IgG (H+L) Cross-Adsorbed Secondary Antibody, Alexa Fluor™ 546 (Thermo Fisher Scientific, #A11081, 1:250), Goat anti-Rabbit IgG (H+L) Highly Cross-Adsorbed Secondary Antibody, Alexa Fluor™ 546 (Thermo Fisher Scientific, #A11035, 1:250), Goat anti-Rabbit IgG (H+L) Highly Cross-Adsorbed Secondary Antibody, Alexa Fluor™ 647 (Thermo Fisher Scientific, #A21245, 1:250).

Samples were stained with DAPI (1 µg/mL) and mounted in a glycerol-based mounting medium containing DAPI. Confocal images were acquired with a Laser Scanning Confocal Microscope TCS SP8 on DMi8 inverted microscope (Leica Microsystems) under the control of Leica Application Suite X version 3.5.5.19976 (Leica Microsystems).

### Western blotting

20 third-instar larvae were dissected in 1× PBS, and 40 wing imaginal discs were collected. Discs were homogenised in 25 μL RIPA buffer (FUJIFILM Wako, #188–02453) plus 25 μL 2× Sample Buffer Solution (Nacalai Tesque, #30566-22) using BioMasher II (Nippi, #893061), then boiled at 95°C for 5 min. Per lane, 20 μL lysate or 2 μL BLUE Star prestained protein ladder (Nippon Genetics, #NE-MWP03) were loaded onto 12% SDS–PAGE gels. Proteins were transferred to PVDF membranes (Millipore, IPVH00010), blocked with 5% skim milk, and then washed in TBST (TBS +0.1% Tween 20). Membranes were incubated overnight at 4°C with mouse anti-Myc tag antibody (MBL, #M192-3, 1:1,000) then probed for 2 h at RT with HRP-conjugated anti-mouse IgG (Cell Signaling Technology, #7076; 1:10,000). Signals were developed with Chemi-Lumi One Super (Nacalai Tesque, #02230) and imaged on a FUSION SOLO.7S.EDGE system (Vilber).

### Wing size, cell size and cell number measurements

Flies were placed on grape juice agar plates with yeast and glucose to lay eggs overnight. The larvae were collected from the agar plates and 30 larvae were placed in fresh yeast-based food to control the larval density. These flies were raised at 25 °C. Adult female flies were collected more than 2 days after eclosion and submerged into 99.6% ethanol to dehydrate for 24 h. The dehydrated flies were dissected to mount their wings using a glycerol-based mounting medium with the dorsal side upward. Images were acquired with a Leica M165 FC stereomicroscope equipped with a Flexacam C3 camera. Wing segmentation and area measurements were performed using the web-based automated wing size measurement tool (Drosophila wing digital twin, https://datamarkin.com/models/drosophila-wings-beta). Areas 0, 1, and 2 were quantified as the anterior parts, whereas areas 4, 6, 7, and 8 were quantified as the posterior parts, respectively (see Fig. S3A). Cell size was measured by counting the hairs within a 0.01 mm² rectangular region located at the L2-L3 intervein for the anterior region or the L4-L5 intervein for the posterior region. Find Maxima tool in Fiji was used to count hairs. The cell size of the whole wing is the average of these two regions. Total cell number was estimated by dividing the measured wing size by the corresponding cell size.

### Quantification of confocal images and statistical analysis

Confocal z-stack images of wing imaginal discs stained with the indicated antibodies and DAPI, as well as adult wing images, were processed in Fiji (ImageJ v1.54p). All statistical analyses were carried out in R (v4.5.1) within RStudio (v2026.10.1+239). The wing pouch was manually outlined for each image to calculate pouch size. Xrp1-positive and c-Dcp-1-positive cells were counted manually with Fiji. For Figs. 1E and 2C, Xrp1 and c-Dcp-1 double-positive cells were counted based on the proximity of the position of these cells. For each wing disc, the total cell number in the wing pouch was estimated by dividing the sum of the DAPI-positive areas within the pouch across the analyzed z-slices by the estimated DAPI-positive area per nucleus. For comparisons between two independent groups, statistical significance was assessed using the Wilcoxon rank-sum test. For comparisons among three or more independent groups, the Kruskal–Wallis test followed by Steel–Dwass tests was used. Statistical significance was defined as follows: *p < 0.05, **p < 0.01, ***p < 0.001; ns, p ≥ 0.05. Sample sizes and the statistical tests used for individual experiments are provided in the corresponding figures and legends. No statistical methods were used to predetermine sample sizes. Unless otherwise indicated, each data point represents an independent biological sample. Independent experiments were repeated at least three times.

### Modeling

For the analysis of the temporal dynamics of Xrp1-positive cells in Fig. 1, we constructed a negative binomial regression model with developmental time (hours after egg laying, AEL) as the explanatory variable and the number of Xrp1-positive cells as the response variable. The logarithm of wing pouch area was included as an offset to account for differences in tissue size. A Poisson regression model was initially fitted, and overdispersion was assessed using the Pearson dispersion statistic. Because substantial overdispersion was detected, negative binomial regression was used. To account for nonlinear temporal dynamics, a quadratic term for AEL was included. Models with and without the quadratic term were compared using Akaike’s information criterion (AIC) and a likelihood ratio test. Model parameters were estimated by maximum likelihood using the glm.nb function in the MASS package in R. To model the relationship between Xrp1 mean fluorescence intensity and hid-GFP positivity shown in Fig. 2, logistic regression was performed, with hid-GFP positivity as the binary response variable and Xrp1 mean fluorescence intensity as the explanatory variable. The threshold for hid-GFP positivity was set at a gray value of 20 based on background fluorescence intensity. Model parameters were estimated using the glm function of the stats package in R. Statistical significance of the association between Xrp1 fluorescence intensity and hid-GFP positivity was assessed based on the regression coefficient for Xrp1 fluorescence intensity.

### The density plot of Xrp1-positive cells in wing discs

24 landmarks were manually placed along the wing pouch boundary using the multi-point tool in Fiji, based on tissue morphology and folds visualized by DAPI staining. Landmark configurations from all wing discs were aligned using generalized Procrustes analysis (GPA), implemented using base R functions. Each configuration was translated to a common origin, scaled to unit centroid size, and iteratively rotated to minimize differences between corresponding landmarks. The same translation, scaling, and rotation were applied to the coordinates of Xrp1-positive cells. Spatial intensity was estimated separately for each disc using Gaussian kernel density estimation (KDE). For visualization, coordinates were rescaled by the ratio of the mean centroid size at each AEL to that of all discs to reflect differences in pouch size. Density values were adjusted by the inverse square of this scaling factor. The mean pouch outline was calculated separately for each AEL. All maps were displayed using a common spatial scale, color scale, and contour levels.

## Resource availability

### Lead contact

Further information and requests for resources and reagents should be directed to and will be fulfilled by the lead contact, Tatsushi Igaki.

### Materials availability

*Drosophila* lines generated in this study are available from the lead contact without restriction.

### Data and code availability

*All original code has been deposited at https://github.com/NakanoTakato/Endogenous_cell_competition and is publicly available as of the date of publication.

*Any additional information required to reanalyze the data reported in this paper is available from the lead contact upon request.

## Author contributions

Takato Nakano: Investigation, Formal analysis, Visualization, Methodology, Software, Writing – original draft, Writing – review & editing;

Bungo Kakemura: Conceptualization, Formal analysis, Visualization, Methodology, Supervision, Writing – original draft, Writing – review & editing;

Tatsushi Igaki: Conceptualization, Supervision, Writing – review & editing

## Competing interests

The authors declare no competing interests.

## Acknowledgements

The authors thank M. Koijima and M. Matsuoka for technical support, M. Matsuyama and T. Kobayashi for the antibodies, E. Nazif for the generation of *Drosophila* wing digital twin, Bloomington Drosophila Stock Center (BDSC, Indiana, USA), Vienna Drosophila Resource Center (VDRC, Vienna, Austria) and Drosophila Genetic Resource Center (DGRC, Japan) for fly stocks. This work was supported in part by grants from the MEXT/JSPS KAKENHI (25KJ1595 to T.N; 26K18294 to B.K; 21H05284 and 21H05039 to T.I), AMED-CREST, Japan Agency for Medical Research and Development (23gm1710002h0002) to T.I., Takeda Science Foundation to B.K. and T.I., and Nagai Memorial Research Scholarship from the Pharmaceutical Society of Japan to T.N.

## Supplementary data

**Fig. S1.**
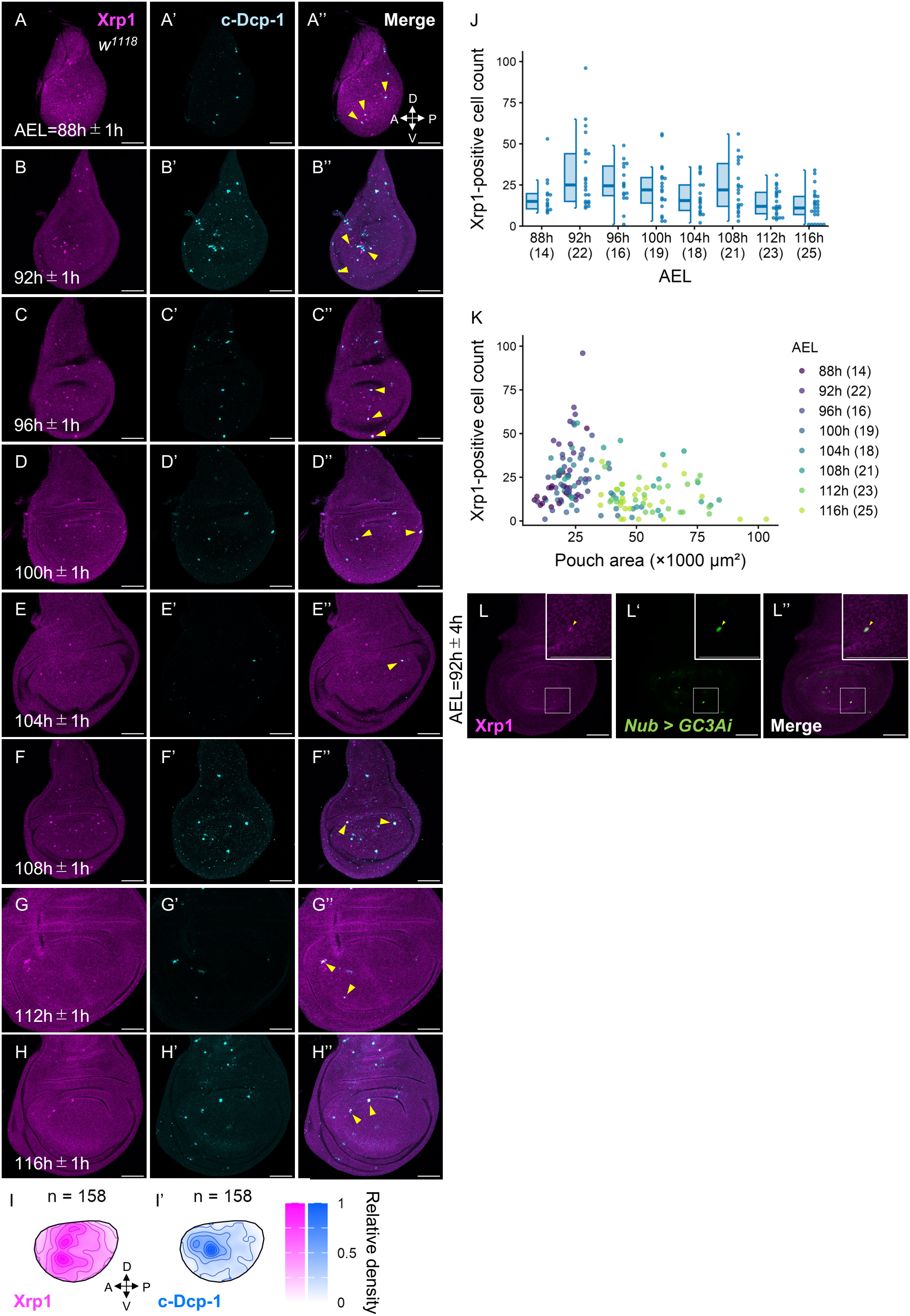
Xrp1 and c-Dcp-1-positive cells in wing pouch during development. (A-H) Wing discs from *w^1118^* larvae collected at the indicated time points AEL. Egg laying was allowed for 2 h. Wing discs were stained with anti-Xrp1 and anti-cleaved Dcp-1 antibodies. Scale bars, 50 μm. Yellow arrowhead, Xrp1 and c-Dcp-1 double positive cell. Panels B, F, and H show the same images as Fig. 1A, B, and C, respectively. (I) Spatial density of Xrp1-positive or c-Dcp-1-positive cells in wing pouches from *w^1118^* larvae. Data were pooled across all AELs (158 discs). Cell coordinates were aligned using generalized Procrustes analysis, and spatial density was visualized using kernel density estimation. Black outlines indicate the mean pouch boundary. (J) Box plot overlaid with dot plot represents Xrp1-positive cell count at each time point AEL. (K) Relationship between Xrp1-positive cell number and wing pouch size. Data points are color-coded by time point AEL. (L-L’’) Wing discs from larvae at 92 h AEL expressing *GC3Ai* under *Nub-Gal4* control were immunostained with anti-Xrp1 antibodies. Scale bars, 50 μm.

**Fig. S2.**
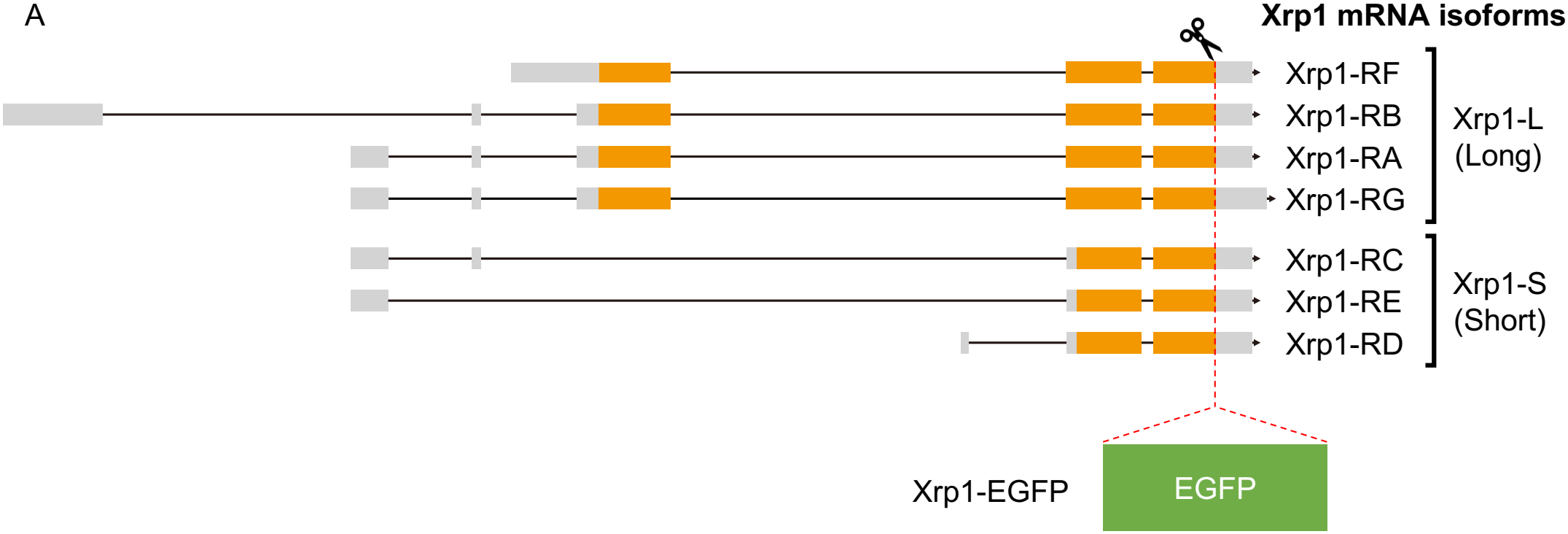
Generation of Xrp1-EGFP. (A) Schematic of the Xrp1-EGFP knock-in alleles. Boxes represent exons and lines represent introns. Colored boxes represent CDS. The EGFP cassette is inserted immediately upstream of the stop codon. See Materials and methods for details.

**Fig. S3.**
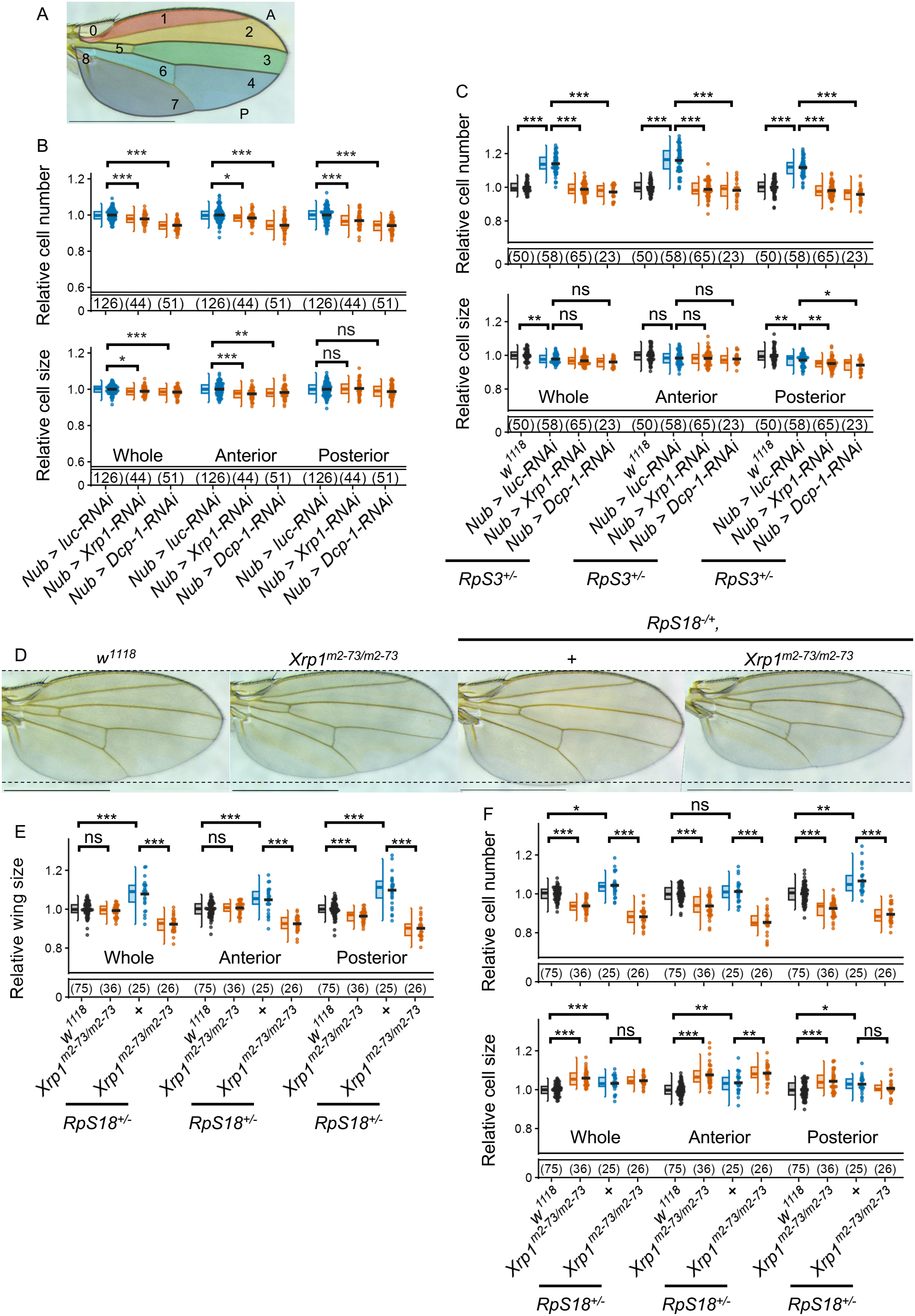
Xrp1 deficiency reduces wing cell number. (A) The schematics showing wing compartment. The compartment 0, 1, and 2 were assigned to anterior (A) region and the compartment 4, 6, 7, and 8 to posterior (P) region in our analysis. (B) Quantification of relative cell size and cell number of adult wing of *Nub > luc-RNAi, Nub >Xrp1-RNAi or Nub >Dcp-1-RNAi*. Numbers in parentheses indicate the sample size. Whole-wing and the anterior and posterior compartments were quantified for each wing. Data were normalized to the *Nub > luc-RNAi*, which was set to 1. Statistical significance was assessed using Kruskal-Wallis test followed by the Steel-Dwass test. (C) Quantification of relative cell size and cell number of adult wings of *w^1118^* or those of *Nub > luc-RNAi, Nub > Xrp1-RNAi or Nub > Dcp-1-RNAi* in *RpS3^+/−^* background. Numbers in parentheses indicate the sample size. Whole-wing and the anterior and posterior compartments were quantified for each wing. Data were normalized to *w^1118^*, which was set to 1. Statistical significance was assessed using Kruskal-Wallis test followed by the Steel-Dwass test. (D) Representative images of adult female *Drosophila* wings of *w^1118^*, *Xrp1^m2-73/m2-73^*, *RpS18^+/−^* or *RpS18^+/−^, Xrp1^m2-73/m2-73^*. Scale bar, 1 mm. (E) Quantification of relative size of adult wing of the genotypes shown in (D). Numbers in parentheses indicate the sample size. The whole wing area and the areas of the anterior and posterior compartments were quantified for each wing. Data were normalized to the *w^1118^*, which was set to 1. Statistical significance was assessed using Kruskal-Wallis test followed by the Steel-Dwass test. (F) Quantification of relative cell size and cell number of adult wings of the genotypes shown in (D). Numbers in parentheses indicate the sample size. Whole-wing and the anterior and posterior compartments were quantified for each wing. Data were normalized to *w^1118^*, which was set to 1. Statistical significance was assessed using Kruskal-Wallis test followed by the Steel-Dwass test.

### Genotypes

**Fig. 1**

**(A-E)** *w^1118^/w^1118^ or Y; +/+; +/+*

**(F)** w*/w* or Y; Nub-Gal4, UAS-GFP / +; UAS-luc-RNAi^TRiP.JF01355^ / +

**(E)** w*/w* or Y; Nub-Gal4, UAS-GFP / +; UAS-Xrp1-RNAi^TRiP.HMS00053^ / +

**(H)** w*/w* or Y; Nub-Gal4, UAS-GFP, UAS-miRHG / +; + / +

**(I)** w^1118^/w^1118^ or Y; +/+; +/+

**(J)** w*/w* or Y; +/+; FRT82B, Xrp1^m2-73^/FRT82B, Xrp1^m2-73^

**(L)** w*/w* or Y; Nub-Gal4, UAS-GFP / +; + / +

**(M)** w*/w* or Y; Nub-Gal4, UAS-GFP, UAS-p35 / +; + / +

**(N)** w*/w* or Y; Nub-Gal4, UAS-GFP, UAS-miRHG / +; + / +

**Fig. 2**

**(A,B)** *w*/w* or Y; hid-EGFP-5’F-WT / +; + / +*

**(C)** w^1118^/w^1118^ or Y; +/+; +/+

**(D)** w*/w* or Y; + / +; Xrp1-EGFP / +

**(E)** w*/w* or Y; + / +; Xrp1-EGFP / RpS3^2^

**(F)** w*/w* or Y; 3×mCherry-Atg8a / +; Xrp1-EGFP / +

**Fig. 3**

**(A)** w^1118^/w^1118^ or Y; +/+; +/+

**(B)** w*/w* or Y; +/+; RpS12^G97D^/RpS12^G97D^

**(D)** w*/w* or Y; Nub-Gal4, UAS-GFP / +; + / +

**(E)** w*/w* or Y; Nub-Gal4, UAS-GFP / UAS-p53^H159N^; + / +

**(G)** w*/w* or Y; Nub-Gal4, UAS-GFP / +; UAS-luc-RNAi^TRiP.JF01355^ / +

**(H)** w*/w* or Y; Nub-Gal4, UAS-GFP / UAS-dcr2; UAS-PERK-RNAi^TRiP.GL00030^ / +

**(I)** w*/w* or Y; Nub-Gal4, UAS-GFP / +; UAS-ATF4-RNAi^TRiP.JF02007^ / +

**(K)** w*/w* or Y; Nub-Gal4, UAS-GFP, UAS-p35 / +; + / +

**(L)** w*/w* or Y; Nub-Gal4, UAS-GFP, UAS-p35 / +; UAS-luc-RNAi^TRiP.JF01355^ / +

**(M)** w*/w* or Y; Nub-Gal4, UAS-GFP, UAS-p35 / UAS-dcr2; UAS-PERK-RNAi^TRiP.GL00030^ / +

**Fig. 4**

**(A,B)** *w*/w* or Y; Nub-Gal4, UAS-GFP / +; UAS-luc-RNAi^TRiP.JF01355^ / + w*/w* or Y; Nub-Gal4, UAS-GFP / +; UAS-Xrp1-RNAi^TRiP.HMS00053^ / + w*/w* or Y; Nub-Gal4, UAS-GFP / UAS-Dcp-1-RNAi^KK106134^; + / +*

**(D)** *w^1118^/w^1118^ or Y; +/+; +/+ w*/w* or Y; Nub-Gal4, UAS-GFP / UAS-SCAT3^DEVD^; UAS-luc-RNAi^TRiP.JF01355^ / + w*/w* or Y; Nub-Gal4, UAS-GFP / UAS-SCAT3^DEVD^; UAS-Xrp1-RNAi^TRiP.HMS00053^ / + w*/w* or Y; Nub-Gal4, UAS-GFP, UAS-p35 / UAS-SCAT3^DEVD^; + / +*

**(E,F)** *w^1118^/w^1118^ or Y; +/+; +/+*

*w*/w* or Y; Nub-Gal4, UAS-GFP / +; UAS-luc-RNAi^TRiP.JF01355^ / RpS3^2^ w*/w* or Y; Nub-Gal4, UAS-GFP / +; UAS-Xrp1-RNAi^TRiP.HMS00053^ / RpS3^2^ w*/w* or Y; Nub-Gal4, UAS-GFP / UAS-Dcp-1-RNAi^KK106134^; RpS3^2^ / +*

**Fig**. S1

**(A-K)** *w^1118^/w^1118^ or Y; +/+; +/+*

**(L)** w*/w* or Y; Nub-Gal4 / +; UAS-GC3Ai / +

**Fig. S3**

**(B)** w*/w* or Y; Nub-Gal4, UAS-GFP / +; UAS-luc-RNAi^TRiP.JF01355^ / + w*/w* or Y; Nub-Gal4, UAS-GFP / +; UAS-Xrp1-RNAi^TRiP.HMS00053^ / + w*/w* or Y; Nub-Gal4, UAS-GFP / UAS-Dcp-1-RNAi^KK106134^; + / +

**(C)** w^1118^/w^1118^ or Y; +/+; +/+

*w*/w* or Y; Nub-Gal4, UAS-GFP / +; UAS-luc-RNAi^TRiP.JF01355^ / RpS3^2^ w*/w* or Y; Nub-Gal4, UAS-GFP / +; UAS-Xrp1-RNAi^TRiP.HMS00053^ / RpS3^2^ w*/w* or Y; Nub-Gal4, UAS-GFP / UAS-Dcp-1-RNAi^KK106134^; RpS3^2^ / +*

**(D-F)** *w^1118^/w^1118^ or Y; +/+; +/+*

*w*/w* or Y; +/+; FRT82B, Xrp1^m2-73^/FRT82B, Xrp1^m2-73^ w^1118^/w* or Y; 42D, RpS18^M(2)56f^, arm-lacZ / +; + / +*

*w*/w* or Y; 42D, RpS18^M(2)56f^, arm-lacZ / +; FRT82B, Xrp1^m2-73^/FRT82B, Xrp1^m2-73^*

## Notes

https://github.com/NakanoTakato/Endogenous_cell_competition

### Competing Interest Statement

The authors have declared no competing interest.

